# EAlign: Evolution-Informed Protein Structure Alignment via Local-to-Global Transformation Search

**DOI:** 10.64898/2026.12.17.774830

**Authors:** Ziting Wang, Zhuoyang Chen, Qiong Luo

## Abstract

**Motivation:** Protein structure alignment, which identifies residue correspondences and a spatial superposition between two proteins, is essential for homology analysis and functional annotation. Most methods are guided by geometric similarity, but geometric similarity alone does not always recover accurate residue correspondences. In challenging cases such as remote homologs, several alignments can be geometrically plausible yet imply different evolutionary correspondences. Evolutionary substitution evidence can help resolve this ambiguity, but existing methods either lack explicit rigid-body geometric consistency (Foldseek) or rely on local backbone geometry rather than the tertiary interaction environment encoded by 3Di (DeepAlign).

**Results:** To address this challenge, we present EAlign, an evolution-informed protein structure alignment method built around two contributions. First, we propose the EAlign score, which integrates amino-acid and 3Di substitution evidence with local orientation and geometric proximity. Second, we introduce a local-to-global strategy consisting of 3Di-based local transformation generation followed by order-relaxed geometric-consensus screening. This strategy restricts costly order-preserving dynamic programming and iterative refinement to a small set of geometrically plausible candidates. On 1,403 curated protein pairs, EAlign achieved the highest macro *F*_1_ scores on MALISAM (69.87%) and MALIDUP (87.13%) and ranked second on HOMSTRAD (91.28%), while running 2.7–6.7 times faster than DeepAlign on pairwise alignment. On SABmark, EAlign achieved the highest AUROC, mAP, and ROC1 on TwiFP and ranked first in mAP and ROC1 and second in AUROC on SupFP. These results demonstrate that integrating evolutionary and geometric evidence improves residue-correspondence accuracy and helps distinguish structurally related proteins from false positives.

**Availability and implementation:** EAlign is avaiable at https://github.com/wangziting111/EAlign_clean. The version used in this publication is archived at https://zenodo.org/records/24269904. The benchmark datasets and experimental results are archived at https://doi.org/10.5281/zenodo.23476316.

## 1 Introduction

Protein structure alignment is a fundamental task for identifying structural and evolutionary relationships between proteins. By establishing residue-level correspondences and a three-dimensional superposition, protein structure alignment supports biological applications such as fold comparison, homology analysis, and structure-based functional annotation (Hasegawa and Holm, 2009). The rapid growth in the availability of predicted protein structures (Varadi et al., 2024) has increased the demand for efficient and accurate protein structure alignment methods. In this paper, we propose EAlign, an evolution-informed protein structure alignment method that integrates evolutionary evidence with geometric constraints.

Classical protein structure alignment methods, including DALI (Holm and Sander, 1993), CE (Shindyalov and Bourne, 1998), and TM-align (Zhang and Skolnick, 2005), rely primarily on geometric similarity. Although effective at identifying overall structural similarity, geometric similarity alone may be insufficient to distinguish between alternative residue correspondences, particularly in regions with repeated secondary structures or locally similar motifs (Godzik, 1996). Consequently, alignments with better geometric scores, such as higher TM-scores or lower RMSDs, do not necessarily provide residue correspondences that are more biologically informative or lead to better performance in downstream biological analyses (Wang et al., 2013; Mayr et al., 2007; Chen et al., 2025; Hasegawa and Holm, 2009). These limitations motivate the incorporation of additional evidence to improve residue-correspondence accuracy.

Evolutionary substitution evidence offers a signal complementary to geometric similarity for assessing residue correspondences. BLOSUM62 (Henikoff and Henikoff, 1992) captures amino-acid substitution preferences in conserved sequence blocks. DeepAlign (Wang et al., 2013) combines BLOSUM62 with CLESUM (Zheng and Liu, 2005), a substitution matrix for local backbone conformations, and has demonstrated improved agreement with manually curated alignments on challenging protein pairs. However, such backbone-based descriptors do not encode the tertiary interactions that characterize a residue’s spatial environment beyond its sequential neighbors.

Foldseek (Van Kempen et al., 2024) addresses this limitation with the 3D interaction (3Di) alphabet, whose states were learned using a vector-quantized variational autoencoder (VQ-VAE) (Van Den Oord et al., 2017) to maximize the evolutionary conservation of tertiary interactions. Nevertheless, Foldseek is optimized for fast structure retrieval. Its default alignment sums amino-acid and 3Di substitution scores without explicitly optimizing geometric consistency under rigid-body superposition, which may limit accuracy on challenging protein pairs. Taken together, these methods leave open the question of how to integrate 3Di-based tertiary-interaction evidence with explicit rigid-body geometric consistency while maintaining computational efficiency.

EAlign addresses this challenge through two key designs. First, we propose the EAlign score, which combines amino-acid and 3Di substitution evidence with local orientation and geometric proximity to guide order-preserving dynamic programming. Second, we design a local-to-global strategy that first generates rigid-body transformation candidates from 3Di-based locally matched fragments and then screens these transformations using order-relaxed geometric consensus. This strategy restricts costly full dynamic programming and iterative refinement to a small set of plausible transformation candidates.

We evaluated EAlign on three curated pairwise-alignment benchmarks and the SupFP and TwiFP subsets of SABmark 1.65 (Van Walle et al., 2005) for alignment-score discrimination. EAlign achieved high residue-correspondence accuracy while maintaining competitive geometric quality and computational efficiency. Our EAlign score also effectively discriminated distant homologs and structural analogs from false-positive targets. These results suggest EAlign’s potential for alignment-guided downstream biological applications.

## 2 Methods

We present EAlign, an evolution-informed framework that computes an order-preserving residue correspondence and a rigid-body superposition between two protein structures.

As illustrated in Figure 1, it follows a local-to-global, coarse-to-fine strategy in three stages. First, we generate candidate rigid-body transformations from local 3Di-fragment matches. Second, we rank these transformations using an order-relaxed geometric-consensus score and retain only those with the strongest global geometric support. Third, we use our EAlign score to convert the retained transformations into order-preserving alignments through dynamic programming and further optimize them through iterative refinement. The alignment with the highest EAlign score, together with its corresponding transformation, is selected as the final result. The designed coarse-to-fine design applies costly dynamic programming and iterative refinement only to promising candidates supported by both local and global geometric evidence, keeping the method efficient.

**Fig. 1:**
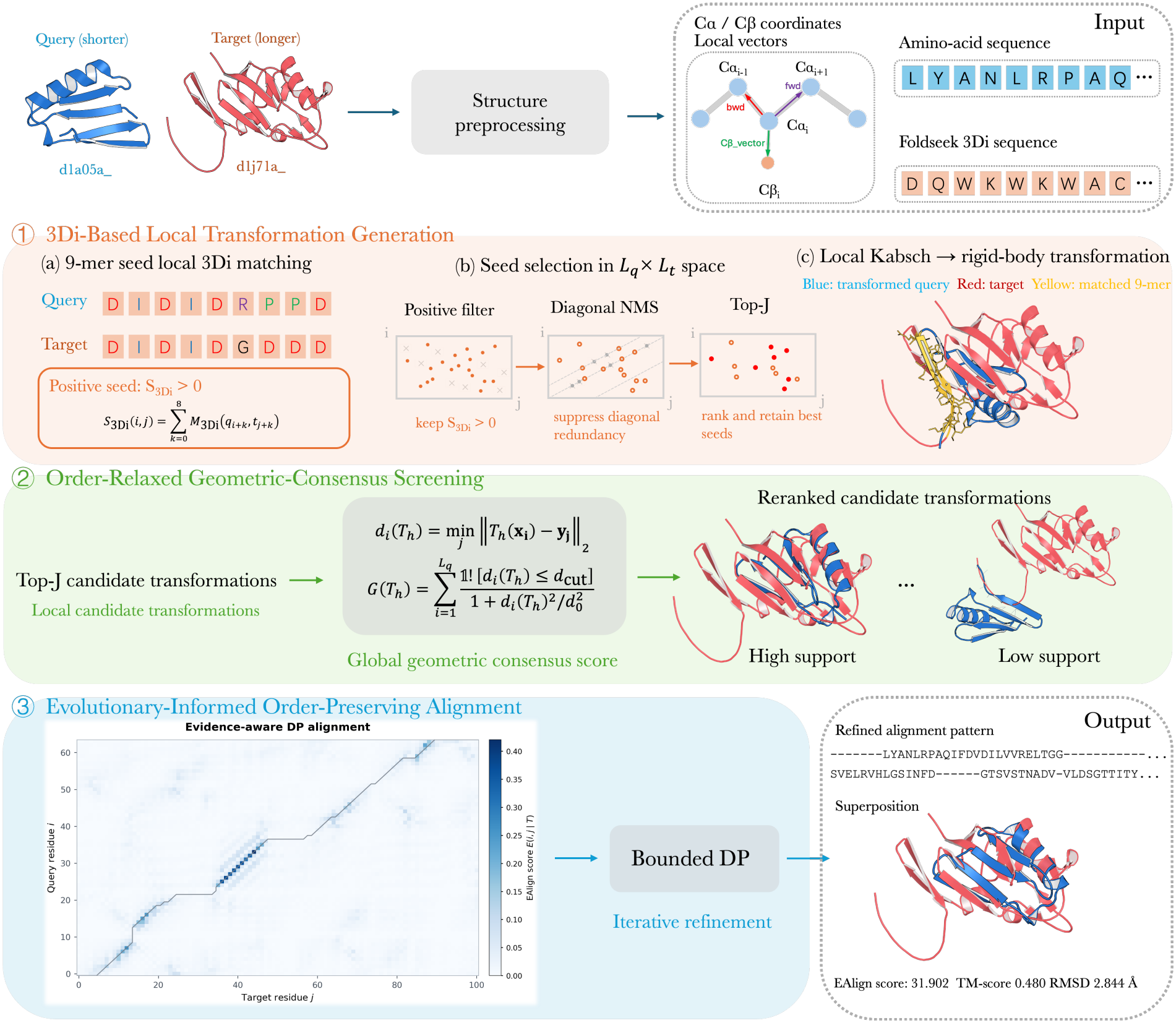
Overview of the EAlign pipeline. Given two protein structures, EAlign extracts C*α*/C*β* coordinates, amino-acid and 3Di sequences, and local vectors. **(1) Local Transformation Generation:** Representative positive-scoring 9-mer matches are selected by diagonal non-maximum suppression, and local Kabsch superposition generates candidate rigid-body transformations. **(2) Geometric-Consensus Screening:** Candidate transformations are ranked by distance-weighted nearest-neighbor support without sequence-order or one-to-one correspondence constraints, and the top candidates are retained for refinement. **(3) Order-Preserving Alignment:** Dynamic programming optimizes the EAlign score, followed by iterative bounded DP and Kabsch refinement. EAlign reports the residue correspondences and corresponding rigid-body transformation, together with the EAlign score, TM-score, and RMSD. All visualizations in the figure are based on an execution trace on a representative MALISAM pair (d1a05a_d1j71a_). **Alt text:** The EAlign workflow illustrates local 3Di matches, geometric-consensus screening, and evolutionary-aware DP.

### 2.1 3Di-based local transformation generation

Given two input protein structures, EAlign designates the shorter structure as the query *P*_*q*_ and the longer structure as the target *P*_*t*_, with lengths *L*_*q*_ ≤ *L*_*t*_.

EAlign uses local 3Di similarity to identify initial transformation candidates. Following Foldseek (Van Kempen et al., 2024), we use the same 3Di encoder to assign each residue one of 20 discrete structural states. We also adopt Foldseek’s BLOSUM-like 3Di substitution matrix, derived from state co-occurrence frequencies in structural alignments, to quantify similarity between 3Di states. Let 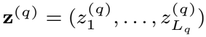 and 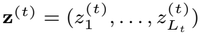 denote query and target 3Di sequences, respectively.

We score every pair of gap-free 3Di fragments of length *K* = 9, an intermediate fragment length chosen to balance sensitivity and stability in local structural matching (Nicholls et al., 2014). For starting positions (*i, j*), the fragment score is

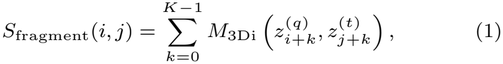

where *M*_3Di_ is the 20 *×* 20 3Di substitution matrix.

We retain fragment pairs with positive scores and apply diagonal non-maximum suppression to eliminate redundant matches. The remaining fragment pairs are ranked by *S*_fragment_, and the top-ranked pairs are selected as seeds for transformation generation. For each retained seed *h* = (*i, j, K, S*_fragment_), we use the Kabsch algorithm (Kabsch, 1976, 1978) to estimate a rigid-body transformation candidate *T*_*h*_ by superposing the corresponding fragments of *P*_*q*_ and *P*_*t*_.

### 2.2 Order-relaxed geometric-consensus screening

Transformations generated from local 3Di matches do not guarantee plausible global superpositions. Although the 3Di alphabet captures local tertiary interactions and provides informative structural evidence (Van Kempen et al., 2024), similar local fragments may occur in globally inconsistent orientations, particularly in repeated motifs or structurally symmetric regions.

To efficiently evaluate the global geometric support of each candidate transformation, we compute a geometric-consensus score from the nearest-neighbor distances between transformed query residues and the target structure. This order-relaxed scoring allows multiple query residues to share the same nearest target residue without enforcing sequence order or one-to-one correspondence.

Let **x**_*i*_ and **y**_*j*_ denote the C*α* coordinates of query residue *i* and target residue *j*, respectively. Each candidate rigid-body transformation *T*_*h*_ maps the query onto the target as *T*_*h*_(**x**) = *R*_*h*_**x** + **t**_*h*_, where *R*_*h*_ is a rotation matrix and **t**_*h*_ is a translation vector.

For each transformed query residue, we compute its nearest-target distance:

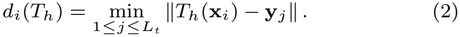

The contribution of query residue *i* is

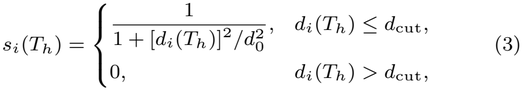

The distance scale *d*_0_ is computed from the shorter-structure length *L*_*q*_ following the TM-score formulation (Zhang and Skolnick, 2005). Following the cutoff initialization used in DeepAlign’s CLEFAPS implementation (Wang, 2020), we set the cutoff *d*_cut_ to 3*d*_0_, with lower and upper bounds of 5 and 15 Å, respectively, to exclude distant residue pairs from the geometric-consensus score. The geometric-consensus score is

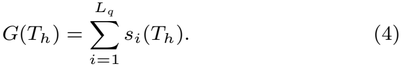

Candidate transformations are ranked by their geometric-consensus scores *G*(*T*_*h*_), and only the top *M* proceed to evolution-informed refinement. We set *M* = 10 by default, following the DeepAlign implementation (Wang, 2020).

Similar to the order-independent spatial matching strategy used in GTalign (Margelevičius, 2024), the geometric-consensus scoring permits individual nearest-neighbor evaluations and offers opportunities for future acceleration through parallelization and spatial indexing.

### 2.3 Design of the EAlign score

The local-to-global strategy identifies promising transformation candidates but does not establish order-preserving residue correspondences. We therefore use our EAlign score to guide dynamic programming and iterative refinement, producing alignments informed by evolutionary and geometric evidence.

For query residue *i* and target residue *j*, under a rigid-body transformation *T* = (*R*, **t**), we evaluate each residue pair’s contribution to the EAlign score as

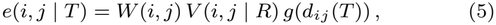

where *W* (*i, j*) captures evolutionary evidence from amino-acid and 3Di substitutions, *V* (*i, j* | *R*) measures local-orientation similarity, and *g*(*d*_*ij*_ (*T*)) measures geometric proximity.

For an alignment *A* under transformation *T*, the EAlign score is defined as

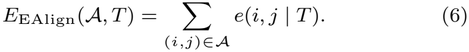

Let 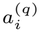 and 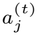 denote the amino-acid identities of query residue *i* and target residue *j*, respectively. 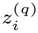 and 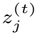 denote the 3Di states. We define

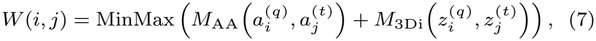

where *M*_AA_ is BLOSUM62, *M*_3Di_ is the 3Di substitution matrix, and MinMax rescales the combined substitution scores to [0, 1] over all *L*_*q*_ *× L*_*t*_ residue pairs of each protein pair.

The local-orientation term *V* (*i, j* | *R*) measures the consistency of residue-centered directions between query residue *i* and target residue *j* after superposition. For each residue *r*, three unit vectors are constructed: **v**_*r*,fwd_ points from the current C*α* atom (*r*) to the succeeding C*α* atom (*r* + 1), **v**_*r*,bwd_ points from the current C*α* atom (*r*) to the preceding C*α* atom (*r* − 1), and **v**_*r*,C*β*_ points from C*α* to C*β*. These vectors characterize the local backbone geometry and side-chain orientation, as illustrated in the structure-preprocessing panel at the top of Figure 1.

The orientation similarity is defined as

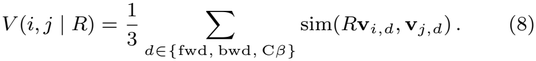

Here, sim(**u, v**) = (1 + clip(**u**^T^**v**, −1, 1))*/*2 denotes the cosine similarity between vectors **u** and **v**, linearly rescaled to [0, 1].

Finally, we explicitly incorporate spatial proximity using a TM-score-based distance kernel with the same scale *d*_0_ defined in Eq. 3:

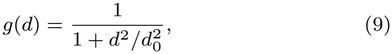

where *d* = *d*_*ij*_ (*T*) = ∥ *T* (**x**_*i*_) − **y**_*j*_ ∥ denotes the C*α* distance between residues *i* and *j* after superposition.

For computational efficiency, EAlign adopts a two-stage dynamic programming (DP) strategy for the transformations retained after geometric-consensus screening. First, full DP is applied with zero gap penalties to obtain an initial order-preserving alignment that maximizes the EAlign score *E*_EAlign_ under each candidate transformation. Second, EAlign performs iterative bounded DP refinement to further improve alignment accuracy. At each iteration, residue-pair scoring and DP are restricted to a corridor around the current alignment path, and the refined alignment is then used to update the rigid-body transformation using the Kabsch algorithm (Kabsch, 1976, 1978). We adopt the refinement settings from the DeepAlign implementation, using a corridor half-width of *b* = 4 and at most 10 iterations (Wang, 2020). Finally, a lightweight post-processing step regularizes each alignment path, after which the alignment with the highest EAlign score and its corresponding transformation are returned.

Additional implementation details are provided in Supplementary Section S1.1.

### 2.4 Datasets

To assess residue-correspondence accuracy, the geometric quality of alignments, and computational efficiency, we evaluated EAlign on three curated pairwise structure-alignment benchmarks: **HOMSTRAD** (1,032 pairs) (Mizuguchi et al., 1998), **MALIDUP** (241 pairs) (Cheng et al., 2008), and **MALISAM** (130 pairs) (Cheng et al., 2007). HOMSTRAD pairs were formed from the first and last members of each family in the August 1, 2022 release. MALIDUP contains homologous domains arising from internal duplication, whereas MALISAM contains structurally analogous motifs.

To evaluate alignment-score discrimination of remote homologs and analogs, we used the Superfamilies false-positive (**SupFP**) and Twilight Zone false-positive (**TwiFP**) subsets of SABmark 1.65 (Van Walle et al., 2005). SupFP comprises 425 groups and focuses on superfamily-level relationships, typically between distant homologs. TwiFP comprises 209 groups and focuses on fold-level structural relationships, including structural analogs (Murzin et al., 1995). Each retained record contains a query–target pair and a binary relationship label. Seven SupFP queries without negative targets were excluded from the query-level ranking metrics. The final evaluation included 3,273 SupFP queries and 1,740 TwiFP queries, corresponding to 60,208 and 33,518 retained pairwise records, respectively. Further dataset processing details are provided in Supplementary Section S5.

### 2.5 Evaluation metrics

#### Pairwise alignment metrics

For pairwise alignment, residue-correspondence accuracy was evaluated against curated reference alignments using precision (*P*), recall (*R*), and their harmonic mean (*F*_1_). Each metric was computed separately for each pair and then averaged across all pairs in the dataset; *F*_1_ was the primary metric.

We also estimated paired-bootstrap 95% confidence intervals for differences in *F*_1_ between EAlign and each baseline method or EAlign variant. Protein pairs were resampled with replacement 10,000 times with a fixed random seed.

Geometric quality was evaluated using RMSD and TM-score, with the latter normalized by the shorter structure length, *L*_min_ = min(*L*_*q*_, *L*_*t*_). We additionally evaluated the evolutionary and geometric consistency of each alignment using the raw EAlign score, the mean score per aligned residue pair (*E*_avg_ = *E*_EAlign_*/N*_ali_), and the shorter-length-normalized score (*E*_EAlign_*/L*_min_). RMSD, TM-score, and all EAlign-based scores were recomputed after a common Kabsch refit of each reported alignment.

#### Discrimination metrics

For each true query in SupFP or TwiFP, positive and negative targets were ranked using the method-specific scores described in Section 2.6. In the primary analysis, *shorter-length normalization* was applied, which reduces length dependence while preserving the contribution of alignment coverage to ranking (Margelevičius, 2024). *Query-length normalization* and *target-length normalization* were also evaluated to assess the sensitivity of the discrimination results to the normalization strategy.

Ranking performance was evaluated independently for each query using AUROC, average precision (AP), and ROC1. ROC1 was defined as the fraction of positive targets scoring strictly higher than every negative target. We report query-level macro averages of AUROC and ROC1, with mean AP denoted by mAP. Further evaluation details are provided in Supplementary Section S5.

#### Failure handling

For DALI, runs with no reported hit and input-processing failures were treated as empty predictions when evaluating residue-correspondence accuracy. Geometric and EAlign-based metrics, together with alignment length, were computed only for reported hits. Runtime summaries included reported-hit and no-hit runs but excluded input-processing failures.

### 2.6 Methods under comparison

#### Curated alignment benchmarks

We compared EAlign with DeepAlign (Wang et al., 2013), TM-align (Zhang and Skolnick, 2005), DALI (Holm and Sander, 1993; Holm, 2022), GTalign (Margelevičius, 2024), and Foldseek (Van Kempen et al., 2024). GTalign was evaluated in three configurations: a CUDA implementation (GTalign-CUDA) and CPU implementations using either one or 20 threads (GTalign-CPU-1 and GTalign-CPU-20). Foldseek was run in exhaustive pairwise-comparison mode. Method-specific processing is documented in Supplementary Section S1.2.

#### SABmark discrimination benchmark

On SupFP and TwiFP, we compared EAlign with DeepAlign, TM-align, CPU-only GTalign, and Foldseek. In the primary analysis, the EAlign and DeepAlign scores were divided by *L*_min_, while TM-align and GTalign used TM-scores normalized by *L*_min_. Foldseek was evaluated separately using its native structural bit score and estimated homology probability, without additional length normalization.

For the sensitivity analyses, the EAlign and DeepAlign scores were divided by the SABmark-defined query or target length (*L*_*q*_ or *L*_*t*_), while TM-align and GTalign used TM-scores normalized by the corresponding structure length. DALI was excluded from SABmark due to the computational cost of exhaustive pairwise comparisons.

### 2.7 Implementation and environment

All experiments were conducted on a CentOS Linux 8 server equipped with two Intel Xeon Gold 5218 CPUs (32 physical cores and 64 logical CPUs), 503 GiB of memory, and one NVIDIA Tesla V100-SXM2-32GB GPU.

For runtime evaluation on the curated pairwise benchmarks, protein pairs were processed sequentially using one process per method. Wall-clock time was measured for each complete single-pair program invocation. EAlign, DeepAlign, TM-align, DALI, Foldseek, and GTalign-CPU-1 each used one CPU thread; GTalign-CPU-20 used 20 CPU threads, while GTalign-CUDA used one process on the V100 GPU.

For the SABmark discrimination experiments, independent pairwise records were processed using 16 parallel processes. Software versions, compilation settings, preprocessing details, and complete command-line configurations are provided in Supplementary Section S1.2.

## 3 Results

### 3.1 EAlign achieves high residue-correspondence accuracy across challenging benchmarks

Table 1 summarizes residue-correspondence accuracy, geometric quality, and runtime on the three curated benchmarks. EAlign achieved the highest macro *F*_1_ scores on MALISAM and MALIDUP, reaching 69.87% and 87.13%, respectively. On HOMSTRAD, both EAlign and DeepAlign achieved highly competitive alignment accuracy, with EAlign achieving slightly higher precision and DeepAlign slightly higher recall and macro *F*_1_.

**Table 1.** Pairwise residue-correspondence accuracy, geometric quality, and runtime. *P, R*, and *F*_1_ are macro averages (%). For an individual alignment, *N*_ali_ denotes the number of aligned residue pairs, and *E*_avg_ = *E*_EAlign_*/N*_ali_ denotes the mean EAlign score per aligned residue pair. *L*_ali_ denotes the mean alignment length across a dataset. Time is the mean wall-clock time per sequential alignment invocation. Dataset sizes (*n*) are in terms of protein-pair counts; numbers in parentheses after DALI indicate successful-hit counts. Bold and underlined values denote the best and second-best results within each dataset, respectively.

| Dataset | Method | *P* (%) ↑ | *R* (%) ↑ | *F*<sub>1</sub> (%) ↑ | RMSD (Å) ↓ | TM-score ↑ | *E*<sub>EAlign</sub> ↑ | *E*<sub>avg</sub> ↑ | *L*<sub>ali</sub> | Time (s) ↓ |
|---|---|---|---|---|---|---|---|---|---|---|
| MALISAM | EAlign | **68.65** | **71.46** | **69.87** | **2.801** | 0.5122 | **20.941** | **0.354** | 58.92 | 0.051 |
| (*n* = 130) | DeepAlign | 65.31 | 69.25 | 67.06 | 2.950 | 0.5097 | 20.496 | 0.341 | 60.03 | 0.135 |
|  | TM-align | 51.75 | 58.66 | 54.87 | 3.120 | 0.5331 | 19.951 | 0.309 | 64.65 | **0.016** |
|  | DALI (120) | 59.24 | 64.29 | 61.53 | 3.082 | 0.5006 | 20.662 | 0.334 | 61.53 | 0.563 |
|  | GTalign-CUDA | 59.06 | 66.69 | 62.50 | 3.053 | **0.5418** | 20.712 | 0.321 | 64.43 | 0.450 |
|  | GTalign-CPU-1 | 53.81 | 61.04 | 57.06 | 3.090 | 0.5344 | 20.154 | 0.312 | 64.41 | 0.039 |
|  | GTalign-CPU-20 | 53.35 | 60.40 | 56.52 | 3.089 | 0.5348 | 20.179 | 0.312 | 64.39 | 0.028 |
|  | Foldseek | 30.90 | 29.90 | 29.94 | 7.302 | 0.2226 | 9.109 | 0.176 | 54.06 | 0.062 |
| MALIDUP | EAlign | **84.90** | **89.94** | **87.13** | **2.500** | 0.6162 | 37.776 | **0.440** | 83.54 | 0.072 |
| (*n* = 241) | DeepAlign | 83.65 | 89.37 | 86.23 | 2.601 | 0.6145 | 37.470 | 0.431 | 84.41 | 0.221 |
|  | TM-align | 74.66 | 83.09 | 78.42 | 2.659 | 0.6379 | 37.654 | 0.415 | 88.32 | **0.026** |
|  | DALI (212) | 71.55 | 77.03 | 74.05 | 2.691 | 0.6203 | **39.783** | 0.430 | 90.04 | 0.694 |
|  | GTalign-CUDA | 75.72 | 83.99 | 79.40 | 2.624 | **0.6390** | 37.804 | 0.418 | 88.19 | 0.456 |
|  | GTalign-CPU-1 | 75.92 | 84.20 | 79.62 | 2.636 | 0.6387 | 37.828 | 0.418 | 88.16 | 0.068 |
|  | GTalign-CPU-20 | 75.99 | 84.28 | 79.69 | 2.632 | 0.6389 | 37.849 | 0.418 | 88.16 | 0.035 |
|  | Foldseek | 63.96 | 65.70 | 64.34 | 5.261 | 0.4437 | 28.169 | 0.327 | 82.02 | 0.071 |
| HOMSTRAD | EAlign | **93.18** | 89.65 | 91.28 | **2.055** | 0.7966 | 114.237 | **0.550** | 198.16 | 0.241 |
| (*n* = 1,032) | DeepAlign | 93.12 | **90.35** | **91.63** | 2.155 | 0.7981 | 114.045 | 0.544 | 199.47 | 1.609 |
|  | TM-align | 89.03 | 87.72 | 88.34 | 2.130 | 0.8118 | 114.011 | 0.538 | 202.09 | 0.149 |
|  | DALI (992) | 88.01 | 85.50 | 86.69 | 2.106 | 0.8036 | **116.446** | 0.549 | 203.22 | 2.250 |
|  | GTalign-CUDA | 89.22 | 87.89 | 88.51 | 2.123 | **0.8119** | 114.059 | 0.539 | 202.03 | 0.471 |
|  | GTalign-CPU-1 | 89.21 | 87.87 | 88.50 | 2.124 | 0.8118 | 114.048 | 0.539 | 202.02 | 0.207 |
|  | GTalign-CPU-20 | 89.20 | 87.86 | 88.49 | 2.125 | 0.8118 | 114.046 | 0.539 | 202.01 | 0.069 |
|  | Foldseek | 85.96 | 83.50 | 84.64 | 3.531 | 0.7278 | 107.416 | 0.505 | 199.33 | **0.065** |

EAlign obtained consistently higher macro *F*_1_ values than TM-align, DALI, all three GTalign configurations, and Foldseek across all three benchmarks. Notably, Foldseek, evaluated using combined 3Di and amino-acid substitution scores, showed substantially lower correspondence accuracy on the MALISAM benchmark, suggesting that these substitution scores alone are insufficient to induce accurate residue correspondences.

Paired-bootstrap confidence intervals supported EAlign’s advantages over TM-align, DALI, all three GTalign configurations, and Foldseek, while the intervals for DeepAlign included zero (Supplementary Table S1).

### 3.2 EAlign maintains competitive geometric quality

In addition to its strong agreement with curated residue correspondences, EAlign also produced geometrically plausible superpositions. As shown in Table 1, EAlign achieved the lowest mean RMSD across all three benchmarks, with mean TM-scores of 0.512, 0.616, and 0.797 on MALISAM, MALIDUP, and HOMSTRAD, respectively. Although EAlign’s TM-scores were slightly lower than those of GTalign and TM-align, which directly optimize TM-score, the differences were within 5.5%. Among its reported hits, DALI also achieved higher mean TM-scores than EAlign on MALIDUP and HOMSTRAD. Notably, several geometry-driven baselines achieved higher TM-scores but lower correspondence accuracy than EAlign, illustrating that higher geometric similarity does not necessarily lead to residue correspondences of higher accuracy.

Under the common Kabsch refitting protocol, EAlign achieved the highest mean EAlign score per aligned residue pair across all three benchmarks. For the unnormalized EAlign score, EAlign ranked first on MALISAM, while DALI achieved the highest values on MALIDUP and HOMSTRAD, and also produced the longest alignments on average. Supplementary Table S2 provides results with higher decimal precision, including EAlign scores normalized by the shorter structure length.

### 3.3 EAlign demonstrates time efficiency and scaling

Under the sequential single-pair protocol, EAlign was 2.7–6.7 times faster than DeepAlign and 9.3–11.0 times faster than DALI across the three benchmarks.

GTalign-CPU-20 was the fastest GTalign configuration, while GTalign-CUDA incurred substantial overhead in single-pair runs. Foldseek incurred temporary-database construction overhead, but became the fastest method on HOMSTRAD pairs, which are generally longer than pairs from MALISAM and MALIDUP. Because GTalign and Foldseek are designed for large-scale structure search, single-pair timings do not fully reflect their potential advantages on throughput.

For clarity of presentation, Fig. 2 shows the runtime trends of EAlign, DeepAlign, TM-align, and DALI with respect to the query–target length product *L*_*q*_*L*_*t*_ across the 1,032 HOMSTRAD pairs. The fitted scaling exponents were 0.832 for EAlign, 1.083 for DeepAlign, and 0.967 for TM-align, indicating slower runtime growth for EAlign. TM-align remained faster on average than EAlign, but the runtime gap narrowed as protein pair size increased. EAlign also ran faster than TM-align on the largest HOMSTRAD pair (Supplementary Table S4). Extended results including GTalign and Foldseek are provided in Supplementary Fig. S1 and Table S3.

**Fig. 2:**
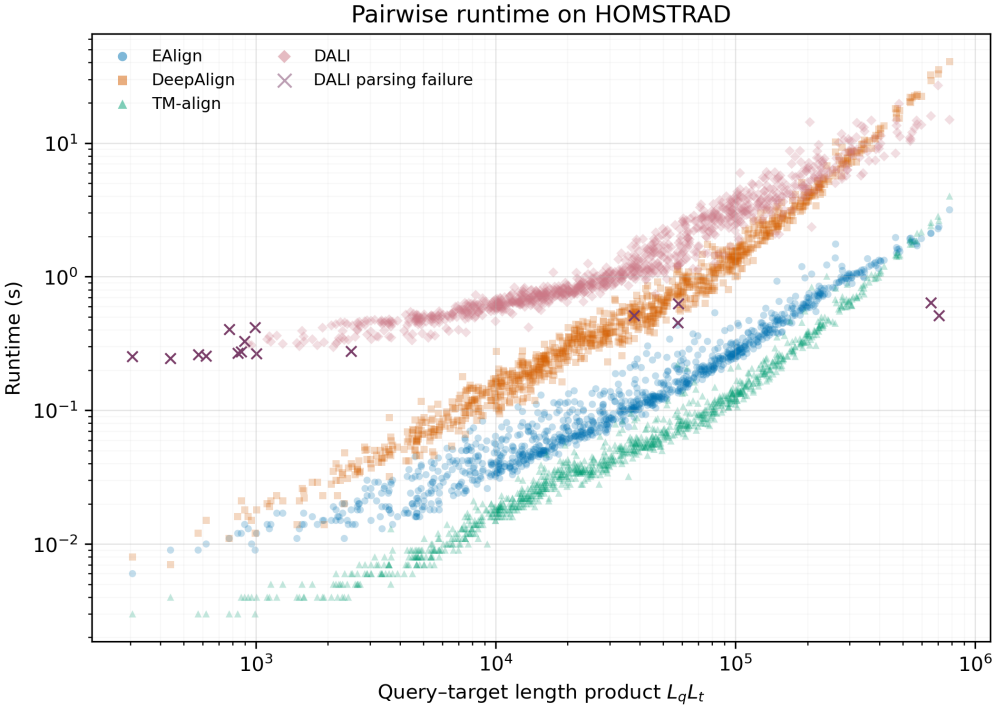
Runtime of EAlign, DeepAlign, TM-align, and DALI on HOMSTRAD. Wall-clock runtime is plotted against the query–target length product *L*_*q*_*L*_*t*_ for all 1,032 protein pairs on log–log axes; crosses indicate DALI parsing failures, which are excluded from the scaling analysis. **Alt text:** Log–log scatter plot comparing runtime scaling with protein-pair size across EAlign, TM-align, DeepAlign, and DALI.

### 3.4 Contributions of different evidence sources to the EAlign score

To isolate the contribution of each evidence source to the EAlign score, we evaluated four leave-one-component-out variants: (i) w/o AA, which removes the amino-acid term from *W*; (ii) w/o 3Di, which removes the 3Di term from *W*; (iii) w/o orientation *V*, which sets *V* = 1; and (iv) w/o distance *g*, which sets *g* = 1.

Table 2 summarizes the effects of removing individual terms from the EAlign score. Removing geometric proximity caused the largest reduction in macro *F*_1_ across all three benchmarks, highlighting its critical role in accurate residue correspondence.

**Table 2.** Ablation of the EAlign score’s components. *P, R*, and *F*_1_ are macro averages (%). The *F*_1_ *<* 0.5 column counts protein pairs with an *F*_1_ score below 0.5. Best values within each dataset are shown in bold.

| Score variant | *P* (%) ↑ | *R* (%) ↑ | *F*<sub>1</sub> (%) ↑ | *F*<sub>1</sub> < 0.5 ↓ |
|---|---|---|---|---|
| **HOMSTRAD** |  |  |  |  |
| Full EAlign | **93.18** | **89.65** | **91.28** | **13** |
| w/o AA | 92.34 | 88.97 | 90.55 | 19 |
| w/o 3Di | 92.93 | 88.50 | 90.53 | 17 |
| w/o orientation *V* | 92.36 | 89.43 | 90.79 | 18 |
| w/o distance *g* | 91.92 | 88.32 | 89.99 | 14 |
| **MALIDUP** |  |  |  |  |
| Full EAlign | **84.90** | **89.94** | **87.13** | **6** |
| w/o AA | 84.00 | 88.82 | 86.13 | 9 |
| w/o 3Di | 82.39 | 84.69 | 83.35 | 12 |
| w/o orientation *V* | 81.83 | 87.43 | 84.33 | 10 |
| w/o distance *g* | 75.87 | 78.47 | 76.94 | 28 |
| **MALISAM** |  |  |  |  |
| Full EAlign | 68.65 | 71.46 | 69.87 | 27 |
| w/o AA | **69.49** | **72.37** | **70.75** | **24** |
| w/o 3Di | 60.47 | 61.06 | 60.63 | 42 |
| w/o orientation *V* | 65.01 | 68.58 | 66.58 | 28 |
| w/o distance *g* | 51.60 | 50.59 | 50.81 | 55 |

The 3Di and local-orientation terms provide information complementary to geometric proximity. Removing either term consistently reduced macro *F*_1_ and increased the number of *F*_1_ *<* 0.5 pairs across all three benchmarks.

The contribution of amino-acid substitution evidence was more dataset-dependent than the other terms. Its removal reduced *F*_1_ on HOMSTRAD and MALIDUP but yielded a slight, statistically inconclusive improvement on MALISAM (+0.89 points; the 95% confidence interval included zero). This result is consistent with MALISAM’s inclusion of structurally analogous protein pairs, for which amino-acid substitution evidence may be less discriminative because of the absence of a clear evolutionary relationship. Detailed paired-bootstrap confidence intervals for the *F*_1_ differences are provided in Supplementary Table S5.

To further investigate the contribution of local structural evidence, we examined MALISAM pairs whose *F*_1_ fell below 0.5 under an ablated score but reached at least 0.5 under Full EAlign. Among the 7 cases rescued relative to w/o orientation *V* and the 20 rescued relative to w/o 3Di, 94.2% and 98.2% of corrections on wrong targets, respectively, involved coherent correspondence shifts (Supplementary Section S3.2). Examples with the largest *F*_1_ recoveries further suggest that local orientation evidence may help refine residue-level register assignments, while 3Di evidence may help resolve larger block-level correspondence displacements (Supplementary Fig. S3).

### 3.5 Geometric-consensus screening balances alignment accuracy and efficiency

To evaluate the contribution of geometric-consensus screening, we compared it with two alternative candidate-ranking strategies: (i) Seed-score-only, which ranks transformations solely by their local 3Di fragment scores without evaluating global geometric consistency; and (ii) Geometry full-DP, which ranks transformations by the maximum cumulative TM-style geometric score obtained using order-preserving DP. All subsequent alignment and refinement procedures remained unchanged.

On MALISAM, Seed-score-only reduced macro *F*_1_ by 4.86 percentage points and increased the number of low-accuracy alignments (*F*_1_ *<* 0.5) from 27 to 34, highlighting the importance of global geometric support for candidate selection. In comparison, Geometry full-DP achieved slightly higher macro *F*_1_ values, but increased mean runtime by 17.8% on MALISAM and 43.2% on HOMSTRAD, with corresponding *F*_1_ gains of only 0.32 and 0.009 percentage points. These results indicate that geometric-consensus screening maintains comparable alignment accuracy with lower computational cost. Detailed settings and complete results are provided in Supplementary Section S4 and Table S8.

### 3.6 Evaluation of structural-relationship discrimination

Table 3 summarizes alignment-score discrimination on the SABmark SupFP and TwiFP benchmarks.

**Table 3.** Alignment-score discrimination on SABmark 1.65 SupFP and TwiFP. AUROC, mAP, and ROC1 are query-level means. Each method uses the ranking score indicated in parentheses, where *L*_min_ denotes the shorter structure length. Group headings report the numbers of evaluated queries and retained pairwise records. Bold and underlined values indicate the best and second-best values, respectively.

| Method (score) | AUROC ↑ | mAP ↑ | ROC1 ↑ |
|---|---|---|---|
| **SupFP** (3,273 queries; 60,208 pairs) |  |  |  |
| EAlign (*E*<sub>EAlign</sub>/*L*<sub>min</sub>) | 0.9815 | **0.9828** | **0.9201** |
| DeepAlign (DeepScore/*L*<sub>min</sub>) | **0.9819** | 0.9827 | 0.9117 |
| TM-align (TM-score<sub>*L*<sub>min</sub></sub>) | 0.9710 | 0.9745 | 0.8970 |
| GTalign-CPU (TM-score<sub>*L*<sub>min</sub></sub>) | 0.9720 | 0.9752 | 0.8998 |
| Foldseek (bit score) | 0.9674 | 0.9703 | 0.8895 |
| Foldseek (homology probability) | 0.9424 | 0.9409 | 0.8671 |
| **TwiFP** (1,740 queries; 33,518 pairs) |  |  |  |
| EAlign (*E*<sub>EAlign</sub>/*L*<sub>min</sub>) | **0.9501** | **0.9525** | **0.7888** |
| DeepAlign (DeepScore/*L*<sub>min</sub>) | 0.9412 | 0.9422 | 0.7444 |
| TM-align (TM-score<sub>*L*<sub>min</sub></sub>) | 0.9330 | 0.9383 | 0.7572 |
| GTalign-CPU (TM-score<sub>*L*<sub>min</sub></sub>) | 0.9281 | 0.9352 | 0.7539 |
| Foldseek (bit score) | 0.9075 | 0.9150 | 0.7130 |
| Foldseek (homology probability) | 0.8522 | 0.8477 | 0.6650 |

On SupFP, EAlign and DeepAlign achieved comparable remote homology detection performance and outperformed the other methods across all three metrics. DeepAlign obtained a slightly higher AUROC, while EAlign achieved the highest mAP and ROC1.

On the fold-level grouped TwiFP benchmark, EAlign achieved the highest AUROC (0.9501), mAP (0.9525), and ROC1 (0.7888) among all methods under comparison. DeepAlign ranked second in AUROC and mAP, while TM-align ranked second in ROC1. Foldseek showed notably lower discrimination performance with both its structural bit score and estimated homology probability.

These results suggest that EAlign’s alignment-based ranking effectively discriminates distant homologs and structural analogs, with particularly strong performance on fold-level comparisons. Additional results using query-length and target-length normalization are provided in Supplementary Tables S10 and S11, respectively, showing trends consistent with those obtained using shorter-length normalization.

## 4 Discussion

Across the curated pairwise benchmarks, EAlign achieved stronger agreement with reference residue correspondences than geometry-driven baselines while maintaining geometric quality and efficient runtime. Score ablations further showed that geometric proximity, 3Di, local orientation, and amino-acid substitution evidence contributed differently to the EAlign score, while screening ablations supported global geometric-consensus screening as a cost-effective strategy for candidate selection. Together with the leading results on SABmark, these findings highlight the value of integrating evolutionary and geometric evidence to achieve both accurate residue correspondence and structural-relationship discrimination.

Despite its efficiency in pairwise alignment, EAlign currently requires exhaustive pairwise comparisons for database search, limiting its scalability to large structure databases. Nevertheless, its pipeline offers opportunities for database-search acceleration, such as precomputing amino-acid, 3Di, and local orientation descriptors, developing indexing strategies for candidate retrieval, and parallelizing geometric-consensus screening. Future work will explore these strategies toward scalable, index-based protein structure database search.

## 6 Author contributions

Ziting Wang conducted the research and wrote the manuscript. Zhuoyang Chen and Qiong Luo advised on the research and revised the manuscript.

## 8 Data availability

The EAlign code is freely available on GitHub at https://github.com/wangziting111/EAlign_clean. The benchmark datasets and experimental results used in this study are publicly available on Zenodo at https://doi.org/10.5281/zenodo.23476316.

