## Supplementary Material for "EAlign: Evolution-Informed Protein Structure Alignment via Local-to-Global Transformation Search"


Ziting Wang, Zhuoyang Chen, and Qiong Luo


This document provides implementation details, evaluation protocols, statistical analyses, and additional results supporting the main manuscript.

#### S1 Supplementary Methods

##### S1.1 EAlign implementation details

As described in the Methods section of the main text, EAlign processes the shorter input structure as the query $\mathcal{P}_q$ and the longer input structure as the target $\mathcal{P}_t$, with lengths $L_q \leq L_t$.

**Local-transformation candidate budget.** EAlign uses 9-residue 3Di seeds. After positive-score filtering and ranking, the number of seeds converted into rigid-body transformation hypotheses is

$$J = \mathrm{clamp}\left(\left\lfloor \frac{L_q L_t}{9^2 \times 6.25} \right\rfloor, 100, 500\right), \tag{S1}$$

where $\mathrm{clamp}(x, a, b) = \min\{b, \max\{a, x\}\}$.

**Evolutionary-weight normalization.** For each structure pair, EAlign first constructs the complete raw evidence matrix

$$r_{ij} = M_{\mathrm{AA}}\left(a_i^{(q)}, a_j^{(t)}\right) + M_{\mathrm{3Di}}\left(z_i^{(q)}, z_j^{(t)}\right), \tag{S2}$$

where $M_{\mathrm{AA}}$ is BLOSUM62 and $M_{\mathrm{3Di}}$ is the Foldseek 3Di substitution matrix. The extrema are evaluated separately for each structure pair over all $L_q L_t$ entries, $r_{\min} = \min_{1 \leq u \leq L_q,\, 1 \leq v \leq L_t} r_{uv}$ and $r_{\max} = \max_{1 \leq u \leq L_q,\, 1 \leq v \leq L_t} r_{uv}$, before applying

$$W(i, j) = \begin{cases} \dfrac{r_{ij} - r_{\min}}{r_{\max} - r_{\min}}, & r_{\max} > r_{\min}, \\ 1, & r_{\max} = r_{\min}. \end{cases} \tag{S3}$$

Thus, $W(i, j) \in [0, 1]$.

**Orientation conventions.** The forward-backbone, backward-backbone, and C$\beta$ directions are obtained by normalizing, respectively, $\mathbf{x}_i - \mathbf{x}_{i-1}$, $\mathbf{x}_i - \mathbf{x}_{i+1}$, and $\mathbf{x}_i - \mathbf{x}_i^{\mathrm{C}\beta}$. For two unit vectors, the orientation contribution is

$$\mathrm{sim}(\mathbf{u}, \mathbf{v}) = \frac{1 + \mathrm{clip}\big(\mathbf{u}^{\mathsf{T}}\mathbf{v}, -1, 1\big)}{2}. \tag{S4}$$

It maps antiparallel, orthogonal, and parallel directions to 0, 0.5, and 1, respectively. Backbone directions are considered valid only when their C$\alpha$–C$\alpha$ distance is in $[2.5, 4.5]$ Å, whereas the C$\alpha$–C$\beta$ direction must have length in $[1.0, 2.0]$ Å. A terminal backbone direction that cannot be constructed contributes 0.5; a direction that fails its distance-validity test contributes 0. EAlign uses observed C$\beta$ coordinates when available and reconstructs missing ones before these directions are calculated.

**Length-dependent distance scales.** Both the geometric-consensus kernel and the evolution-informed alignment use $L = L_q$ to define

$$d_0(L) = \begin{cases} 0.5, & L \leq 15, \\ \max\big\{0.5,\ 1.24(L - 15)^{1/3} - 1.8\big\}, & L > 15, \end{cases} \quad \text{Å}. \tag{S5}$$

The order-relaxed screening stage uses the cutoff

$$d_{\mathrm{cut}}(L) = \min\big\{15\,\text{Å},\ \max\big\{5\,\text{Å},\ 3d_0(L)\big\}\big\}, \tag{S6}$$

which restricts the cutoff to $[5, 15]$ Å.

**Order-preserving dynamic programming and bounded refinement.** Geometric-consensus screening retains the top $M = 10$ transformations for order-preserving alignment. For a retained transformation $T_h$, EAlign constructs the complete $L_q \times L_t$ compatibility matrix $e(i, j \mid T_h)$ defined in the main-text Methods and applies the zero-gap recurrence

$$F_h(i, j) = \max \begin{cases} F_h(i - 1, j), \\ F_h(i, j - 1), \\ F_h(i - 1, j - 1) + e(i, j \mid T_h) \end{cases}, \tag{S7}$$

with $F_h(i, 0) = F_h(0, j) = 0$. Traceback from $(L_q, L_t)$ gives the coarse order-preserving alignment, and Kabsch superposition of its residue pairs gives the updated transformation.

The subsequent bounded refinement uses a corridor of half-width $b = 4$ around the current traceback path. Both compatibility-score evaluation and dynamic programming are restricted to this corridor. After each iteration, EAlign recomputes the Kabsch transformation and rebuilds the corridor around the updated path. Refinement uses at most $N_{\mathrm{max}} = 10$ iterations and stops early when the absolute change in the EAlign score $E_{\mathrm{EAlign}}$ is below $\delta = 10^{-6}$. Both the full and bounded dynamic programs use zero gap-opening and gap-extension penalties.

**Path regularization and final candidate ranking.** The zero-gap objective can retain short isolated diagonal fragments. EAlign therefore removes every maximal contiguous aligned fragment shorter than four residue pairs. Each retained fragment is then extended forward and backward along the sequence diagonal under the current pose. The extension distance is

$$d_{\mathrm{ext}}(L) = \min\{15\,\text{Å}, \max\{5\,\text{Å}, d_0(L)\}\}. \tag{S8}$$

An unassigned residue pair is accepted when either its transformed $C\alpha$ distance is below $d_{\mathrm{ext}}$ or the relevant local-backbone direction similarity exceeds 0.6. If exactly one residue is already assigned, the competing assignment replaces the existing one only when it has a smaller transformed distance or a higher direction-similarity score. Extension stops at a sequence boundary, an irreconcilable assignment conflict, or the first pair that fails both criteria.

After extension, EAlign obtains a Kabsch pose from the surviving pairs and removes pairs whose transformed distance exceeds the TM-score outlier cutoff

$$d_8(L) = 1.5L^{0.3} + 3.5 \quad \text{Å}. \tag{S9}$$

The pose is then refitted to the cleaned correspondence. Finally, every regularized candidate is rescored using the EAlign score $E_{\mathrm{EAlign}}$. Candidates are ranked by this final score, and the highest-scoring correspondence and transformation are returned.

#### S1.2 Software versions and execution settings

**Software builds and versions.** The evaluated EAlign executable was the manuscript implementation distributed with the accompanying artifact and was compiled with GCC/G++ 8.5.0 and `-O3`. DeepAlign was the distributed DeepAlign v1.4 executable (20 August 2018). TM-align was version 20220412, compiled with GCC/G++ 8.5.0 using `-O3-ffast-math`. DALI was DaliLite v5. Foldseek was the precompiled Linux AVX2 build recommended in the Foldseek README (Git revision prefix `463739e0014a`, downloaded from `https://mmseqs.com/foldseek/foldseek-linux-avx2.tar.gz`). Both GTalign executables reported version 1.0.1. GTalign-CUDA was the precompiled GPU executable from the Linux installer package. The CPU/multiprocessing executable was compiled after applying the artifact's finalization patch, which prevents a shutdown wait when no alignment-writer finalization request is pending and does not alter the alignment algorithm. For reference, the repository builds the corresponding CUDA executable with `BUILD_and_INSTALL__GPU__unix.sh`, which configures CMake with `-DGPUINUSE=1`. The evaluated patched CPU executable was built with:

```
cd baselines/GTalign
git apply ../../experiments/01_pairwise_alignment/gtalign_cpu_finalize.patch
cmake -S src -B buildmp_patched \
  -DGPUINUSE=0 -DFASTMATH=1 -DCMAKE_BUILD_TYPE=Release \
  -DCMAKE_INSTALL_PREFIX="$PWD/patched_cpu"
cmake --build buildmp_patched --parallel
cmake --install buildmp_patched
cd ../..
```

**Pairwise-alignment protocol.** All 1,403 MALISAM, MALIDUP, and HOMSTRAD pairs were processed with one outer worker per method. EAlign, DeepAlign, TM-align, Foldseek, and DALI therefore ran one alignment process at a time; Foldseek additionally used `--threads 1`. GTalign-CUDA used one GPU process. GTalign-CPU was run as two explicitly separated conditions, with one or 20 internal threads (GTalign-CPU-1 and GTalign-CPU-20). The corresponding driver invocations were:

```
python3 experiments/01_pairwise_alignment/run_pairwise_alignment.py \
  --method ealign --workers 1
python3 experiments/01_pairwise_alignment/run_pairwise_alignment.py \
  --method deepalign --workers 1
python3 experiments/01_pairwise_alignment/run_pairwise_alignment.py \
  --method tmalign --workers 1
python3 experiments/01_pairwise_alignment/run_pairwise_alignment.py \
  --method foldseek --workers 1
python3 experiments/01_pairwise_alignment/run_pairwise_alignment.py \
  --method gtalign_cuda --workers 1
python3 experiments/01_pairwise_alignment/run_pairwise_alignment.py \
  --method gtalign_patched_cpu \
  --workers 1 --cpu-threads 1
python3 experiments/01_pairwise_alignment/run_pairwise_alignment.py \
  --method gtalign_patched_cpu \
  --workers 1 --cpu-threads 20
python3 experiments/01_pairwise_alignment/run_homstrad_dali_direct.py \
  --benchmark <dataset> --jobs 1 \
  --output-root test_results/pairwise_runs/dali/<dataset>
```

Here `<dataset>` denotes `malisam`, `malidup`, or `homstrad`. The binary-level commands were:

```
ealign PDB1 PDB2 -p 1 -o CASE_ID
DeepAlign PDB1 PDB2 -p 1 -o CASE_ID
TMalign PDB1 PDB2

dali.pl --pdbfile1 q.pdb --pdbid1 q001 \
  --pdbfile2 t.pdb --pdbid2 t001 --dat1 DAT --dat2 DAT \
  --outfmt summary,alignments,equivalences,transrot --title CASE_ID

foldseek easy-search PDB1 PDB2 result.tsv tmp \
  --alignment-type 2 --exhaustive-search 1 -e inf \
  --max-seqs 1 --threads 1 \
  --format-output query,target,qstart,qend,tstart,tend,qlen,tlen,\
qseq,tseq,qca,tca,qaln,taln,bits,evalue,prob,alnlen

gtalign --qrs=PDB1 --rfs=PDB2 -o OUTPUT_DIR --hetatm \
  --dev-min-length=3 --speed=0 --pre-score=0 -s 0 \
  --add-search-by-ss --dev-mem=4096 --nhits=1 --nalns=1 \
  --outfmt=1
```

For GTalign-CPU, the last command additionally used `--cpu-threads=1` or `--cpu-threads=20`, together with `--cpu-threads-reading=1`. MALIDUP coordinate records contain legacy text after PDB column 66; this suffix was removed only for Foldseek's temporary MALIDUP inputs, without changing coordinates or residue identifiers.

**SABmark retrieval protocol.** For each of SupFP and TwiFP, EAlign, DeepAlign, TM-align, and Foldseek used 16 outer workers. Every Foldseek subprocess used one internal thread. The patched GTalign-CPU executable used 16 outer workers and two internal CPU threads per process. Thus the reported mean pair time is the mean wall-clock duration of one alignment subprocess, not the elapsed time of the entire parallel batch. The driver-level invocations were:

```
python3 experiments/03_sabmark_retrieval/run_twi_sup_fp_ealign.py \
  <subset> --workers 16
python3 experiments/03_sabmark_retrieval/run_twi_sup_fp_deepalign.py \
  <subset> --workers 16
python3 experiments/03_sabmark_retrieval/run_twi_sup_fp_tmalign.py \
  <subset> --workers 16
python3 experiments/03_sabmark_retrieval/run_twi_sup_fp_foldseek.py \
  <subset> --workers 16
python3 experiments/03_sabmark_retrieval/run_twi_sup_fp_gtalign.py \
  <subset> --backend cpu \
  --binary GTALIGN_PATCHED_CPU --workers 16 --cpu-threads 2
```

Here `<subset>` is `supfp` or `twifp`. Each method processed the retained TT and TF records in their original `seq1`→`seq2` direction. The corresponding binary-level commands were:

```
ealign PDB1 PDB2 -p 1 -o RECORD_ID
DeepAlign PDB1 PDB2
TMalign PDB1 PDB2

foldseek easy-search query.pdb target.pdb result.tsv tmp \
  --alignment-type 2 --exhaustive-search 1 -e inf --threads 1 \
  --format-output query,target,bits,evalue,prob,alnlen,\
qstart,qend,tstart,tend,qlen,tlen

gtalign --qrs=PDB1 --rfs=PDB2 -o OUTPUT_DIR --hetatm \
  --dev-min-length=3 --speed=0 --pre-score=0 -s 0 \
  --add-search-by-ss --dev-mem=4096 --outfmt=1 \
  --cpu-threads=2
```

For Foldseek only, each SABmark input was normalized in a temporary directory by retaining the first model and first encountered protein chain and by removing legacy text after column 66 from `ATOM`/`HETATM` records. The source SABmark files used by all other methods were unchanged.

#### S1.3 Code, data, and reproducibility resources

The EAlign source code and experiment drivers are publicly available at `https://github.com/wangziting111/EAlign_clean`. The software snapshot used in this study is archived at `https://zenodo.org/records/24269904`. The benchmark datasets, dataset manifests, checksums, and experimental results are archived at `https://doi.org/10.5281/zenodo.23476316`. The `experiments` directory in the source repository contains the driver scripts corresponding to the command-line configurations reported in Supplementary Section S1.2.

### S2 Pairwise alignment evaluation

**Fixed inputs and reference pairs.** The evaluation uses the same ordered pair of PDB files for all evaluated methods. The pair manifest comprises 130 MALISAM, 241 MALIDUP, and 1,032 HOMSTRAD cases. Each manifest row records the pair ID, both input paths, the released reference alignment, and file checksums. The HOMSTRAD benchmark was constructed from the August 1, 2022 release downloaded from the official website (`https://mizuguchilab.org/homstrad/`); the first and last members of each family were compared. Only columns in which both reference residues are uppercase define aligned pairs.

**Alignment extraction.** EAlign and DeepAlign are invoked as `binary A.pdb B.pdb -p 1 -o pair_id`; residue pairs are read from their two-row FASTA outputs. TM-align is invoked as `TMalign A.pdb B.pdb`, and pairs are read from its reported two-row alignment. DaliLite v5 is run in direct pairwise mode in an isolated temporary directory using `dali.pl` with `--pdbfile1 q.pdb`, `--pdbid1 q001`, `--pdbfile2 t.pdb`, `--pdbid2 t001`, `--dat1 DAT`, `--dat2 DAT`. Thus, DSSP parsing and DAT import occur within the same DALI invocation as alignment. The rank-1 *structural equivalences*, rather than the printed sequence display, define DALI residue pairs. Under the default DaliLite v5 reporting threshold ($Z > 2$), runs without a reported alignment are treated as no-hit cases;

the reporting threshold is not modified for the benchmark. The released `*.dali.ali` files are not substituted for a fresh DaliLite v5 result. Because DALI import may omit residues with incomplete backbone information, DAT indices are mapped back to the original PDB residues before scoring.

**Scoring and reporting.** All extracted pairs are converted to the same ungapped, domain-local residue indices as the reference. For each case, precision, recall, and $F_1$ are computed from the intersection of predicted and reference residue-pair sets; A structure-parsing failure and a successful DALI run with no reported hit ($Z \leq 2$) both contribute an empty prediction ($P = R = F_1 = 0$). Paired confidence intervals resample pair IDs, not individual residues, 10,000 times with seed 42.

**Paired uncertainty for method comparisons.** For each dataset and baseline, we form the per-pair differences $d_i = F_{1,i}(\text{EAlign}) - F_{1,i}(\text{baseline})$. A bootstrap replicate samples the dataset's $N$ pair IDs with replacement and records the mean of the sampled differences. Table S1 reports $\Delta F_1 = \overline{d}$ and the 2.5th and 97.5th percentiles of 10,000 replicates, in percentage points. The same all-pair scoring rule is used throughout: DALI no-hit runs and DALI input-processing failures have $F_1 = 0$. All comparisons are reproduced from `test_results/01_pairwise_alignment/evaluation/per_pair.csv` by running `python3experiments/01_pairwise_alignment/analyze_pairwise_evaluation.py`. With its defaults, the script compares EAlign with all seven baselines and writes the tables to `test_results/01_pairwise_alignment/statistics`. It also accepts repeatable `--method2` and `--dataset` arguments.

**DALI no-hit runs and input-processing failures.** We distinguish a completed DALI invocation with no reported $Z > 2$ hit from a DALI input-processing failure. The former occurred for 10 MALISAM, 26 MALIDUP, and 24 HOMSTRAD pairs (60 total); these runs completed normally but contribute an empty prediction. No input-processing failures occurred for MALISAM pairs; failures occurred for three MALIDUP and 16 HOMSTRAD pairs. Inspection of the DALI import logs grouped the 19 failures into three modes. Twelve pairs contained at least one chain shorter than 30 CA residues and did not produce the expected imported DAT and report files. Six pairs (`d2dri__`, `HCV_NS3`, `ins`, `ltn`, `prc`, and `rhv`) failed during PDB/DSSP import because the same residue identifier was associated with inconsistent residue types. In the remaining HOMSTRAD case (`sermam`), one split structure used the nonstandard chain identifier `[`, and DALI imported zero chains for that structure. All 19 cases are retained in the fixed benchmark and scored as empty predictions, preserving identical input pairs and accuracy denominators across methods. DALI runtime statistics include completed hit and no-hit runs but exclude these failed invocations.

**EAlign score summaries for pairwise alignments** To compare the evolutionary and geometric consistency of the correspondences returned by different methods, we rescored every saved alignment after a common Kabsch refit. Let $E_{\text{EAlign}}$ denote the sum of the EAlign values over the reported residue pairs, $N_{\text{ali}}$ the number of aligned residue pairs, and $L_{\text{min}}$ the shorter input-structure length. Table S2 reports per-dataset macro means.

The per-aligned-pair normalization reduces the direct influence of alignment coverage. Under this normalization, EAlign achieved the highest macro mean on all three datasets.

Table S1: Dataset-specific paired-bootstrap uncertainty for the main pairwise method comparisons. $\Delta F_1$ is EAlign minus the compared method in percentage points; positive values favor EAlign. Intervals are 95% percentile bootstrap confidence intervals from 10,000 paired resamples with seed 42.

| Dataset | Comparison | $\Delta F_1$ | 95% CI |
| --- | --- | ---: | ---: |
| HOMSTRAD | EAlign − DeepAlign | −0.35 | [−0.73, 0.04] |
| | EAlign − TM-align | 2.95 | [2.41, 3.49] |
| | EAlign − DALI | 4.60 | [3.56, 5.70] |
| | EAlign − GTalign-CUDA | 2.77 | [2.28, 3.28] |
| | EAlign − GTalign-CPU-1 | 2.79 | [2.28, 3.30] |
| | EAlign − GTalign-CPU-20 | 2.79 | [2.29, 3.30] |
| | EAlign − Foldseek | 6.64 | [5.95, 7.34] |
| MALIDUP | EAlign − DeepAlign | 0.91 | [−1.16, 2.83] |
| | EAlign − TM-align | 8.72 | [6.68, 10.97] |
| | EAlign − DALI | 13.08 | [9.35, 16.90] |
| | EAlign − GTalign-CUDA | 7.73 | [5.76, 9.87] |
| | EAlign − GTalign-CPU-1 | 7.51 | [5.65, 9.49] |
| | EAlign − GTalign-CPU-20 | 7.44 | [5.60, 9.41] |
| | EAlign − Foldseek | 22.79 | [20.07, 25.53] |
| MALISAM | EAlign − DeepAlign | 2.81 | [−2.11, 7.52] |
| | EAlign − TM-align | 15.00 | [8.63, 21.55] |
| | EAlign − DALI | 8.34 | [2.06, 14.77] |
| | EAlign − GTalign-CUDA | 7.36 | [1.59, 12.97] |
| | EAlign − GTalign-CPU-1 | 12.81 | [6.95, 18.62] |
| | EAlign − GTalign-CPU-20 | 13.35 | [7.42, 19.32] |
| | EAlign − Foldseek | 39.93 | [34.33, 45.41] |

**Complete runtime comparison.** Figure S1 extends the main-text runtime-scaling analysis with GTalign-CUDA, GTalign-CPU-1, GTalign-CPU-20, and Foldseek. Table S3 reports the corresponding power-law fits, while Table S4 reports runtimes on the HOMSTRAD pair with the largest product of protein lengths.

Table S2: EAlign score summaries for alignments returned by each method. $E_{\text{EAlign}}$ is the EAlign score, $E_{\text{EAlign}}/N_{\text{ali}}$ is the mean per aligned residue pair, and $E_{\text{EAlign}}/L_{\text{min}}$ normalizes the EAlign score by the shorter input structure length. Values are macro means over successfully scored cases. $L_{\text{ali}}$ is the mean alignment length (number of aligned residue pairs). DALI values are conditional on its 120 MALISAM, 212 MALIDUP, and 992 HOMSTRAD reported hits; all other methods include every pair in each dataset. Bold and underlined values denote the highest and second-highest values, respectively. Displayed values are rounded to five decimal places; rank formatting is based on the unrounded macro means.

| Method | $L_{\text{ali}}$ | $E_{\text{EAlign}}$ | $E_{\text{EAlign}}/N_{\text{ali}}$ | $E_{\text{EAlign}}/L_{\text{min}}$ |
| --- | ---: | ---: | ---: | ---: |
| **MALISAM** ($n = 130$) | | | | |
| EAlign | 58.92 | **20.94110** | **0.35425** | **0.27184** |
| DeepAlign | 60.03 | 20.49631 | $\underline{0.34074}$ | 0.26633 |
| TM-align | 64.65 | 19.95132 | 0.30878 | 0.25963 |
| DALI (120) | 61.53 | 20.66186 | 0.33449 | 0.26559 |
| GTalign-CUDA | 64.43 | $\underline{20.71234}$ | 0.32078 | $\underline{0.26932}$ |
| GTalign-CPU-1 | 64.41 | 20.15368 | 0.31164 | 0.26101 |
| GTalign-CPU-20 | 64.39 | 20.17886 | 0.31184 | 0.26128 |
| Foldseek | 54.06 | 9.10945 | 0.17641 | 0.11850 |
| **MALIDUP** ($n = 241$) | | | | |
| EAlign | 83.54 | 37.77575 | **0.43982** | 0.36318 |
| DeepAlign | 84.41 | 37.46967 | $\underline{0.43053}$ | 0.35947 |
| TM-align | 88.32 | 37.65410 | 0.41452 | 0.36067 |
| DALI (212) | 90.04 | **39.78302** | 0.42999 | **0.36414** |
| GTalign-CUDA | 88.19 | 37.80398 | 0.41805 | 0.36297 |
| GTalign-CPU-1 | 88.16 | 37.82780 | 0.41821 | 0.36312 |
| GTalign-CPU-20 | 88.16 | $\underline{37.84934}$ | 0.41846 | $\underline{0.36330}$ |
| Foldseek | 82.02 | 28.16894 | 0.32723 | 0.27064 |
| **HOMSTRAD** ($n = 1{,}032$) | | | | |
| EAlign | 198.16 | $\underline{114.23668}$ | **0.54986** | 0.50976 |
| DeepAlign | 199.47 | 114.04522 | 0.54438 | 0.50924 |
| TM-align | 202.09 | 114.01077 | 0.53811 | 0.50992 |
| DALI (992) | 203.22 | **116.44621** | $\underline{0.54921}$ | **0.51357** |
| GTalign-CUDA | 202.03 | 114.05904 | 0.53884 | $\underline{0.51035}$ |
| GTalign-CPU-1 | 202.02 | 114.04808 | 0.53874 | 0.51030 |
| GTalign-CPU-20 | 202.01 | 114.04573 | 0.53870 | 0.51027 |
| Foldseek | 199.33 | 107.41552 | 0.50455 | 0.47298 |

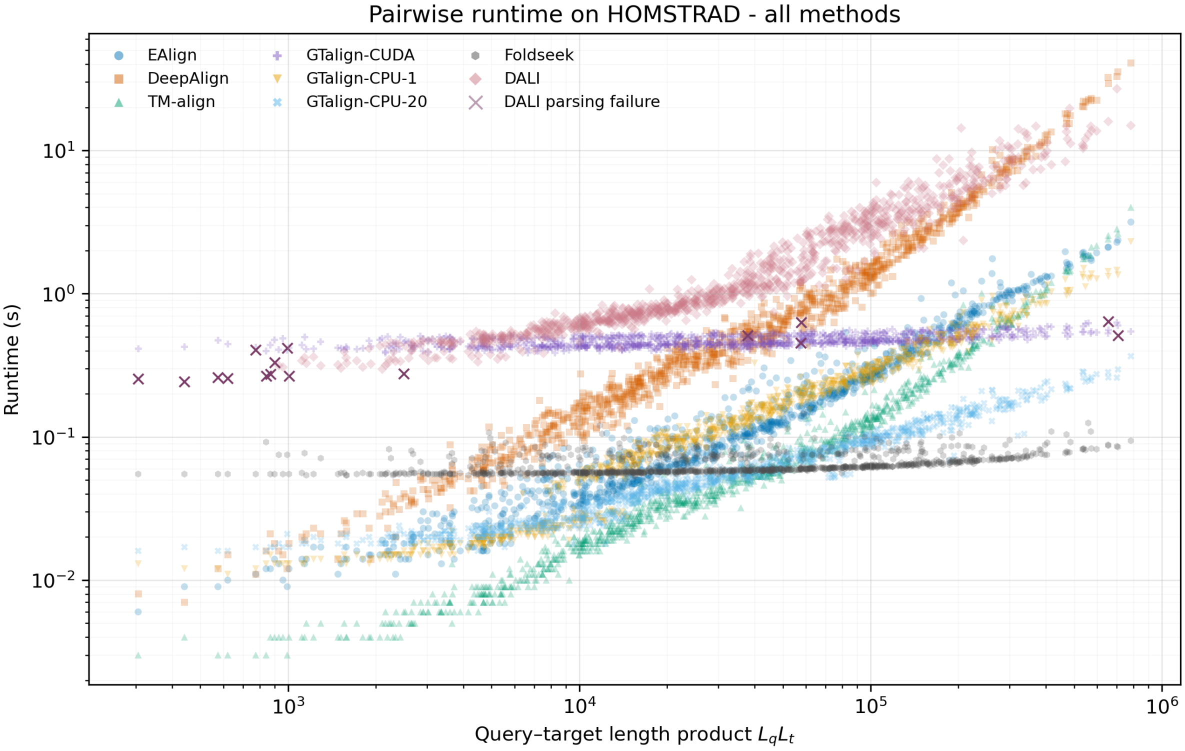


Figure S1: Complete pairwise runtime scaling comparison on the 1,032 HOMSTRAD pairs. Each point represents one pair, with pair size measured as $L_qL_t$; both axes are logarithmic. EAlign, DeepAlign, TM-align, GTalign-CUDA, GTalign-CPU-1, GTalign-CPU-20, and Foldseek include all 1,032 pairs. The DALI fit includes 1,016 completed hit and no-hit runs; its 16 input-processing failures are shown separately and excluded from the fit.

Table S3: Power-law fits for the complete HOMSTRAD runtime comparison. Runtime is modeled as $\log_{10} t = a + \beta \log_{10}(L_qL_t)$; $\beta$ is the empirical scaling exponent, $a$ is the fitted intercept, and $R^2$ is calculated in logarithmic space. DALI includes its 1,016 completed hit and no-hit runs; all other methods include all 1,032 pairs.

| Method | Pairs | $\beta$ | $a$ | $R^2$ |
| --- | ---: | ---: | ---: | ---: |
| EAlign | 1,032 | 0.832 | −4.681 | 0.946 |
| DeepAlign | 1,032 | 1.083 | −5.199 | 0.972 |
| TM-align | 1,032 | 0.967 | −5.631 | 0.962 |
| DALI | 1,016 | 0.662 | −2.853 | 0.909 |
| GTalign-CUDA | 1,032 | 0.036 | −0.489 | 0.325 |
| GTalign-CPU-1 | 1,032 | 0.827 | −4.672 | 0.959 |
| GTalign-CPU-20 | 1,032 | 0.467 | −3.366 | 0.947 |
| Foldseek | 1,032 | 0.047 | −1.405 | 0.188 |

Table S4: Runtime on the HOMSTRAD pair with the largest $L_qL_t$ (`PEP-utilizers_NC`; $L_q = 872$, $L_t = 898$). Times are subprocess wall-clock measurements under the sequential single-pair protocol; GTalign-CPU-1 and GTalign-CPU-20 use one and 20 internal threads, respectively. Relative runtime is normalized to EAlign.

| Method | Wall-clock time (s) | Relative time |
| --- | ---: | ---: |
| EAlign | 3.163 | 1.00× |
| DeepAlign | 40.781 | 12.89× |
| TM-align | 4.007 | 1.27× |
| DALI | 14.929 | 4.72× |
| GTalign-CUDA | 0.545 | 0.17× |
| GTalign-CPU-1 | 2.308 | 0.73× |
| GTalign-CPU-20 | 0.366 | 0.12× |
| Foldseek | 0.094 | 0.03× |

### S3 EAlign score ablation analyses

#### S3.1 Statistical analysis

From the EAlign repository root, the five binaries and their benchmark outputs can be regenerated with `python3 experiments/02_score_ablation/ablation_ealign_score.py`, selecting `baseline`, `without-aa`, `without-3di`, `without-vector`, and `without-distance`, with one benchmark worker. The build script sets only the compile-time evidence switches associated with the selected variant and then runs the same benchmark driver for all three datasets.

Accordingly, macro precision, recall, and $F_1$ are arithmetic means of the per-pair `uppercase_precision`, `uppercase_recall`, and `uppercase_f1` metrics. We define the signed table entry as $\Delta F_1 = F_1(\text{variant}) - F_1(\text{Full})$ and a bad case as a pair with $F_1 < 0.5$. For uncertainty estimation, the unit of resampling is a structure pair. Within each dataset and comparison, we compute the vector of paired differences $F_{1,i}(\text{Full}) - F_{1,i}(\text{variant})$, resample its pair indices with replacement 10,000 times, and report the 2.5th and 97.5th percentiles of the bootstrap means. A fixed seed of 42 is used. The analysis script verifies identical pair identifiers before resampling and is provided as `experiments/02_score_ablation/analyze_ealign_score_ablation.py`. The default inputs are the five released per-pair tables in `test_results/02_score_ablation/ablation_inputs`. Running this script with its defaults (equivalently, with `--bootstrap 10000 --seed 42`) regenerates the main-text score-ablation table and Supplementary Table S5, writing the summary and paired intervals to `test_results/02_score_ablation/ealign_score_ablation_statistics`.

#### S3.2 Rescued-failure mechanism analysis

**Case selection and restored correspondences.** We analyzed MALISAM pairs for which $F_1(\text{ablation}) < 0.5$ and $F_1(\text{Full}) \geq 0.5$, referred to as rescued failures.

Let $r(i)$, $f(i)$, and $a(i)$ denote the target-residue indices assigned to query residue $i$ by the reference, Full EAlign, and the ablated variant, respectively.

A restored reference correspondence satisfies $f(i) = r(i)$ and $a(i) \neq r(i)$. Restored correspondences were classified as wrong-target corrections when $a(i)$ was defined, or missing-correspondence recoveries when $a(i)$ was undefined. Only wrong-target corrections were included in the shift analysis.

**Shift metric.** For each wrong-target correction, we defined the target-register offset as $\delta_i = a(i) - r(i)$.

A coherent shifted block was defined as a maximal run of at least three wrong-target corrections in which query indices, reference-target indices, and ablated-target indices each increase by one at successive positions, yielding a constant $\delta_i$.

We measured coherent-shift coverage as

$$C_{\text{shift}} = \frac{\text{Wrong-target corrections in coherent blocks}}{\text{All wrong-target corrections}}. \tag{S10}$$

Coverage was computed by pooling wrong-target corrections across all rescued pairs for each ablation.

Table S5: Paired-bootstrap uncertainty for the EAlign-score ablations. $\Delta_{\text{Full}}$ denotes mean $F_1(\text{Full}) - F_1(\text{variant})$ in percentage points; positive values favor Full EAlign. Intervals are 95% percentile bootstrap confidence intervals from 10,000 paired resamples.

| Dataset | Variant | $\Delta_{\text{Full}}$ | 95% CI |
|---|---|---:|---:|
| HOMSTRAD | w/o AA | 0.73 | [0.43, 1.08] |
| | w/o 3Di | 0.75 | [0.48, 1.01] |
| | w/o orientation $V$ | 0.50 | [0.25, 0.72] |
| | w/o distance $g$ | 1.29 | [0.86, 1.71] |
| MALIDUP | w/o AA | 1.00 | [0.20, 2.01] |
| | w/o 3Di | 3.78 | [2.04, 5.60] |
| | w/o orientation $V$ | 2.80 | [1.85, 3.89] |
| | w/o distance $g$ | 10.20 | [8.17, 12.36] |
| MALISAM | w/o AA | −0.89 | [−4.07, 2.36] |
| | w/o 3Di | 9.23 | [4.14, 14.21] |
| | w/o orientation $V$ | 3.29 | [−0.02, 6.41] |
| | w/o distance $g$ | 19.06 | [13.77, 24.59] |

Table S6: Coherent-shift coverage among MALISAM rescued failures. Restored correspondences match the reference under Full EAlign but not under the corresponding ablation. Wrong-target corrections are restored correspondences that the ablation maps to another target residue; the remaining restored correspondences are left unaligned by the ablation. Coverage is computed over wrong-target corrections, for which a target offset is defined.

| Ablation | Rescued protein pairs | Restored correspondences | Wrong-target corrections | In coherent blocks $n$ (%) |
|---|---:|---:|---:|---:|
| w/o orientation $V$ | 7 | 167 | 137 | 129 (94.2%) |
| w/o 3Di | 20 | 642 | 491 | 482 (98.2%) |

**Results.** As shown in Table S6, 7 and 20 MALISAM pairs were rescued relative to the w/o $V$ and w/o 3Di variants, respectively.

For w/o $V$, Full EAlign restored 167 reference correspondences, including 137 wrong-target corrections. Of these, 129 (94.2%) belonged to coherent shifted blocks.

For w/o 3Di, Full EAlign restored 642 reference correspondences, including 491 wrong-target corrections, of which 482 (98.2%) belonged to coherent shifted blocks.

Thus, among the selected rescued failures, most wrong-target corrections occurred within coherent correspondence shifts rather than as isolated mismatches.

The analysis is reproduced by running `python3experiments/02_score_ablation/analyze_ealign_score_mechanisms.py`. It writes the per-pair results, all detected blocks, the aggregate summary, and the maximum-rescue cases to `test_results/02_score_ablation/coherent_shift`. The default minimum block length is three and may be changed with `--min-block-length`.

**Maximum rescued examples.** To illustrate the correspondence errors corrected by the full EAlign score, we selected the rescued pair with the largest $F_1(\text{Full}) - F_1(\text{ablation})$ for each ablation. Figure S2 compares the resulting structural superpositions, Figure S3

Table S7: Residue-level alignment patterns for the maximally rescued MALISAM cases: `d1okra_d1m98a1` under the w/o orientation $V$ variant and `d1is8a_d1umwa1` under the w/o 3Di variant. For each pair, the released MALISAM reference alignment, the Full EAlign result, and the corresponding ablated alignment are shown.

| Pair | Alignment source | Residue-level alignment |
| --- | --- | --- |
| `d1okra_d1m98a1` | Reference | `A: KGGFNSLVLNFVEKedLSQDEIEELRNILNKK------KGGFNSLVLNFVEKEdlSQDEI`<br>`B: AADVVPATIARFKQ--LSAEDQLALIWFAYLEmgktitLSANANAILVTIQGI--DPGQQ`<br>`A: EELRNILNK-----`<br>`B: ITVLRNCVVdmgfd` |
|  | Full EAlign | `A: KGGFNSLVLNFVEKEDLSQDEIEELRNILNKKK-------GGFNSLVLNFVEKEDLSQDE`<br>`B: AADVVPATIARFK--QLSAEDQLALIWFAYLE-MGKTITLSANANAILVTIQGID--PGQ`<br>`A: IEELRNILNK-----`<br>`B: QITVLRNCVVDMGFD` |
| | w/o orientation $V$ | `A: KGGFNSLVLNFVEKEDL--SQDEIEELRNILNKKKG--------GFNSLVLNFVEKEDLS`<br>`B: AADVVPATIARFKQLSAEDQLALIWFAYLEMGKT--ITLSANANAILVTIQGID------`<br>`A: QDEIEE-------LRNILNK------`<br>`B: ------PGQQITVLRNCV--VDMGFD` |
| `d1is8a_d1umwa1` | Reference | `A: ----------edHDEMVIVKdIDmfsmcehhlvpfvGRVHIGYLPNkqpAGVGVVIEath`<br>`B: pifwvskwvdysDKYGLGYQ-LC-------------DNSVGVLFND---STRLILYN---`<br>`A: kmnskTVTSTMLGvf------------reDPKTREEFLTLIRS---------------`<br>`B: ----dGDSLQYIErdgtesyltvsshpnsLMKKITLLKYFRNYmsehllkaganitpr` |
|  | Full EAlign | `A: E-----------DHDEMVIVKDIDMFSMCEHHLVPFVGRVHIGYLPNKQPAGVGVVIEAT`<br>`B: -PIFWVSKWVDYSDKYGLGYQLC--------------DNSVGVLFND---STRLILYN--`<br>`A: HKMNSKT--VTSTMLGVFR---------------EDPKTREEFLTLIRS-----------`<br>`B: -------DGDSLQYIE---RDGTESYLTVSSHPNSLMKKITLLKYFRNYMSEHLLKAGAN`<br>`A: ----`<br>`B: ITPR` |
|  | w/o 3Di | `A: EDHDEMVIVKDIDMFSMCEHHLVPFVG-----RVHIGYLPNKQPAGVGVVIEATHKMNSK`<br>`B: ---------------------------PIFWVSKWVDYSD---KYGLGYQL--------C`<br>`A: TVTSTMLGVFRE--------------------------------------DPKTREEFLT`<br>`B: DNSVGVLF----NDSTRLILYNDGDSLQYIERDGTESYLTVSSHPNSLMKKITLLKYFRN`<br>`A: LIRS------------`<br>`B: YMSEHLLKAGANITPR` |

visualizes the reference, Full EAlign, and ablated correspondences, and Table S7 provides the residue-level alignments for direct inspection.

For w/o $V$, the maximally rescued pair was `d1okra_d1m98a1`, whose $F_1$ increased from 0.264 to 0.957 under Full EAlign. The ablated alignment contained two long coherent blocks with a $+4$ residue offset and a shorter block with a $+1$ offset, illustrating systematic register shifts that were corrected by the full score.

For w/o 3Di, the maximally rescued pair was `d1is8a_d1umwa1`, whose $F_1$ increased from 0 to 0.931 under Full EAlign. The ablated alignment exhibited multiple coherent blocks displaced from their reference positions, with offsets of $+3$, $-18$, and $-19$. Full EAlign largely restored the reference correspondences, correcting these block-level displacements.

For the w/o-$V$ example, the query structure retained a superposition similar to that obtained by Full EAlign despite local register shifts in the residue correspondences. In contrast, removing 3Di produced a more pronounced change in the query's rigid-body orientation relative to the target, accompanied by larger block-level correspondence displacements (Fig. S2). These examples suggest that local-orientation evidence may help refine residue-level register assignments, whereas 3Di evidence may also help resolve more distant correspondence alternatives. Because these interpretations are based on two maximally rescued cases, they are illustrative and may not generalize to all protein pairs.

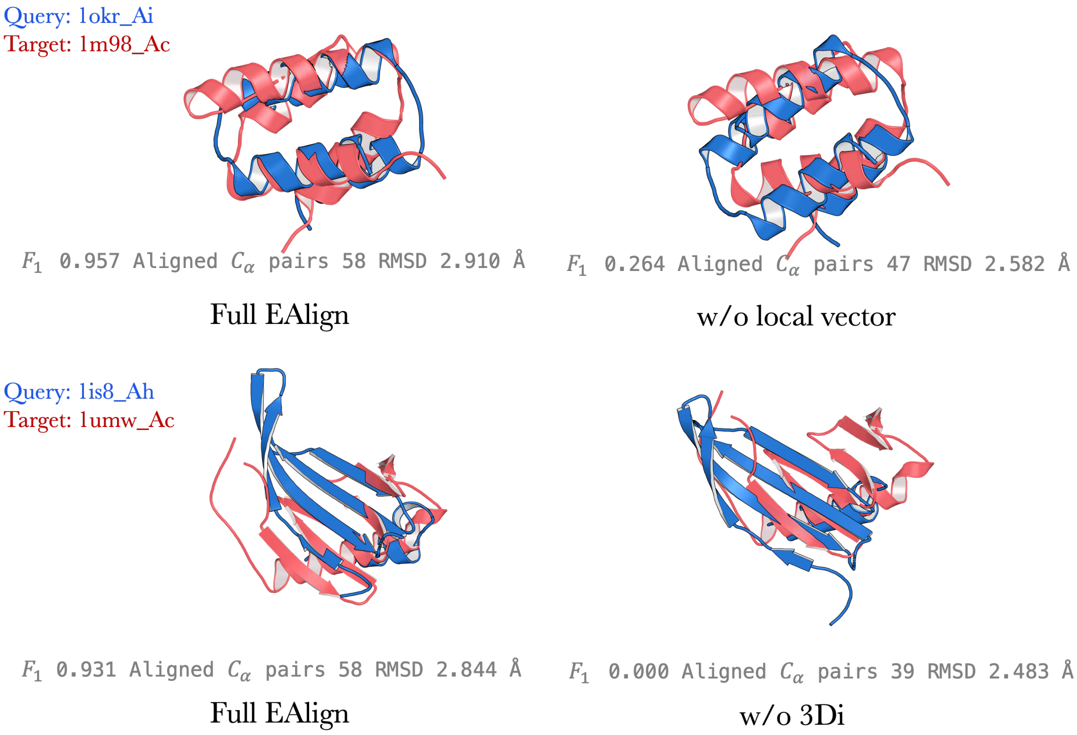


Figure S2: Structural superpositions of the maximally rescued MALISAM pairs. Query structures (blue) were rigidly superposed onto their corresponding targets (red) using transformations obtained from Full EAlign (left) and the respective ablated variants (right). Top: `d1okra_d1m98a1`, Full EAlign versus w/o orientation $V$. Bottom: `d1is8a_d1umwa1`, Full EAlign versus w/o 3Di.

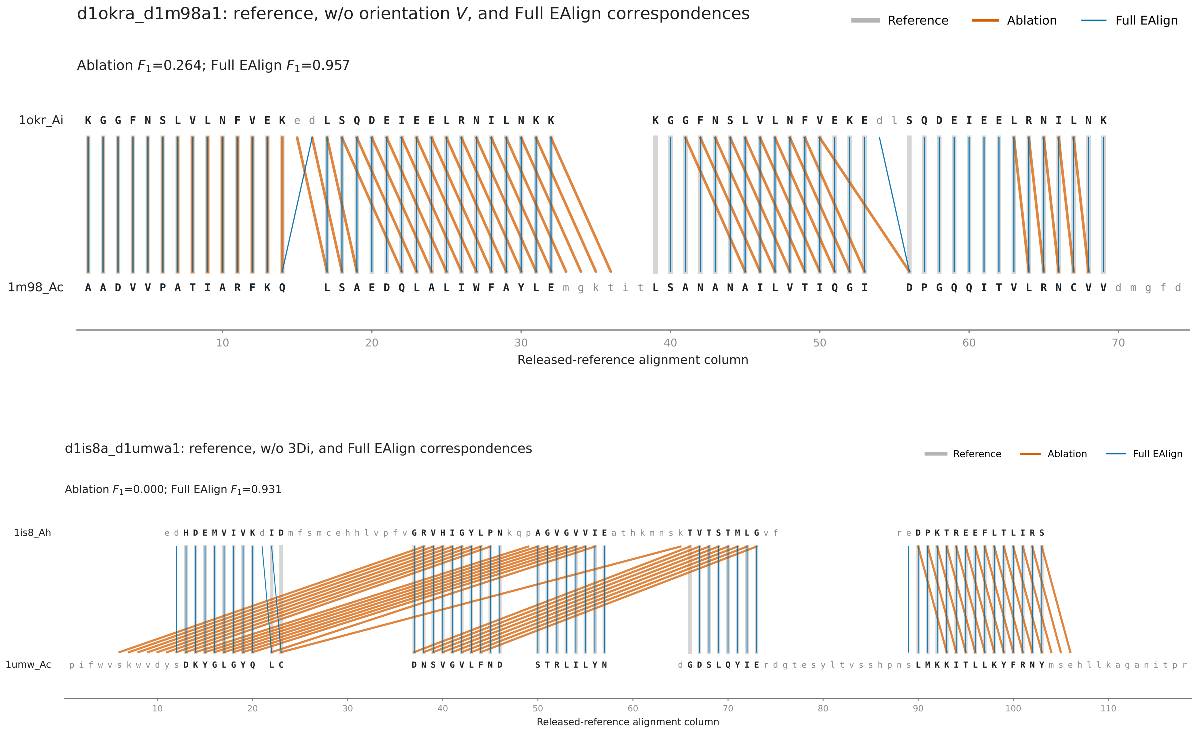


Figure S3: Correspondence patterns for the maximally rescued w/o-$V$ (top) and w/o-3Di (bottom) cases. Reference, ablated, and Full EAlign correspondences are overlaid using the MALISAM reference alignment as the horizontal coordinate system. The examples illustrate coherent register shifts and block-level correspondence displacements.

### S4 Candidate-screening ablations

We compared the order-relaxed geometric-consensus screening used by Full EAlign with two alternatives:

1. Seed-score-only: candidate transformations are ranked directly by the 3Di score of the local fragment match. Only the local fragment score is used; global geometric consensus is not considered during candidate screening.

2. Geometry full-DP: a geometry-only, zero-gap, order-preserving dynamic program is applied to every candidate transformation, and candidates are ranked by the resulting alignment scores. For query residue $i$ and target residue $j$, the matrix element is

   $$S_{ij}^{\mathrm{geo}}(T_h) = \frac{1}{1 + \left\| T_h(\mathbf{x}_i) - \mathbf{y}_j \right\|^2 / d_0^2}. \tag{S11}$$

   We then compute the maximum-scoring order-preserving correspondence using zero gap penalties:

   $$D_{i,j}^{(h)} = \max \left\{ D_{i-1,j}^{(h)}, D_{i,j-1}^{(h)}, D_{i-1,j-1}^{(h)} + S_{ij}^{\mathrm{geo}}(T_h) \right\}, \tag{S12}$$

   The candidate-ranking score is

   $$C_{\mathrm{geo}}(T_h) = \frac{D_{L_q,L_t}^{(h)}}{L_q}. \tag{S13}$$

All variants then retained the top 10 candidates and used the original full-DP alignment and refinement stages guided by the EAlign score.

Table S8: Candidate-screening ablations on the three curated pairwise-alignment benchmarks. Precision ($P$), recall ($R$), and $F_1$ are per-pair macro averages reported as percentages. $\Delta F_1 = F_1(\text{variant}) - F_1(\text{Full EAlign})$ is reported in percentage points; positive values favor the variant. The low-$F_1$ count is the number of pairs with pair-level $F_1 < 0.5$. Runtime is the mean subprocess wall-clock time per pair, and $\Delta t = 100[t_{\text{variant}}/t_{\text{Full}} - 1]\%$; positive values indicate longer runtime. All variants returned an alignment for every benchmark pair.

| Screening variant | $P$ (%) ↑ | $R$ (%) ↑ | $F_1$ (%) ↑ | $\Delta F_1$ (pp) ↑ | No. with $F_1 < 0.5$ ↓ | Mean time (s) ↓ | $\Delta t$ (%) ↓ |
| --- | --- | --- | --- | --- | --- | --- | --- |
| **HOMSTRAD** | | | | | | | |
| Full EAlign | 93.18 | 89.65 | 91.28 | – | 13 | 0.2412 | – |
| Seed-score-only | 93.01 | 89.48 | 91.12 | −0.167 | 17 | 0.2080 | −13.8% |
| Geometry full-DP | 93.19 | 89.65 | 91.29 | +0.009 | 12 | 0.3454 | +43.2% |
| **MALIDUP** | | | | | | | |
| Full EAlign | 84.90 | 89.94 | 87.13 | – | 6 | 0.0718 | – |
| Seed-score-only | 84.53 | 89.59 | 86.78 | −0.351 | 7 | 0.0725 | +1.0% |
| Geometry full-DP | 85.36 | 90.65 | 87.72 | +0.585 | 5 | 0.0852 | +18.6% |
| **MALISAM** | | | | | | | |
| Full EAlign | 68.65 | 71.46 | 69.87 | – | 27 | 0.0506 | – |
| Seed-score-only | 64.05 | 66.36 | 65.01 | −4.859 | 34 | 0.0480 | −5.3% |
| Geometry full-DP | 68.91 | 71.82 | 70.19 | +0.320 | 26 | 0.0597 | +17.8% |

### S5 SABmark retrieval evaluation

**Data preprocessing.** We used the released DeepFoldProtein metadata for the SABmark 1.65 Superfamilies false-positive (SupFP) and Twilight Zone false-positive (TwiFP) subsets together with the corresponding SCOP 1.65 domain coordinates. Each metadata record was classified according to its two true-member flags as true–true (TT), true–false (TF), or false–false (FF). We discarded FF records because they do not contain a true member that can serve as a retrieval query, and retained every TT and TF record. Each retained record was aligned once in its original `seq1`→`seq2` order and was tracked by a `record_id` derived from its original metadata line.

Table S9: Composition of the SABmark false-positive subsets after preprocessing. TT, TF, and FF denote true–true, true–false, and false–false metadata records, respectively. FF records were removed, whereas TT and TF records were retained as independent pairwise-alignment inputs. The final column reports evaluated queries relative to all true-member queries.

| Dataset | No. of groups | TT records | TF records | FF records removed | Retained pairwise records | Evaluated/all true-member queries |
| --- | --- | --- | --- | --- | --- | --- |
| SupFP | 425 | 19,092 | 41,116 | 18,887 | 60,208 | 3,273/3,280 |
| TwiFP | 209 | 10,667 | 22,851 | 10,538 | 33,518 | 1,740/1,740 |

**Record-level alignment and query relations.** Every retained metadata record was run independently for each method. For a true-member query within a group, its TT partners were treated as positive targets and the false members connected to it by TF records were treated as negative targets.

**Ranking scores.** For query $q$ and target $t$, with lengths $L_q$ and $L_t$, EAlign and DeepAlign scores were normalized by the shorter input length. TM-align and GTalign used the TM-score normalized by the shorter input structure, whereas Foldseek used its bit score and estimated homology probability as separate ranking scores. The ranking scores were

$$
\begin{aligned}
S_{\mathrm{TM}}(q,t) &= \mathrm{TMscore}_{\min(L_q,L_t)}, \\
S_{\mathrm{Deep}}(q,t) &= \frac{\mathrm{DeepScore}(q,t)}{\min(L_q,L_t)}, \\
S_{\mathrm{EAlign}}(q,t) &= \frac{E_{\mathrm{EAlign}}(q,t)}{\min(L_q,L_t)}, \\
S_{\mathrm{Foldseek,bit}}(q,t) &= \mathrm{bitScore}(q,t), \\
S_{\mathrm{Foldseek,prob}}(q,t) &= \mathrm{prob}(q,t), \\
S_{\mathrm{GTalign}}(q,t) &= \mathrm{TMscore}_{\min(L_q,L_t)}.
\end{aligned}
\tag{S14}
$$

Higher scores indicate stronger predicted structural relationships. For GTalign, we selected the reported TM-score whose normalization length corresponds to the shorter input structure; this is not defined as the maximum of its query- and target-normalized TM-scores.

**Query-wise metrics.** Metrics were computed independently for each true query. Let $P_q$ and $N_q$ denote its positive and negative target sets and let $s(q,t)$ denote a ranking score. AUROC was computed from all positive–negative comparisons,

$$
\mathrm{AUROC}_q = \frac{1}{|P_q||N_q|} \sum_{p \in P_q} \sum_{n \in N_q} c_q(p,n), \tag{S15}
$$

where $c_q(p,n)$ is 1 if $s(q,p) > s(q,n)$, $1/2$ if the two scores are equal, and 0 otherwise. Average precision was calculated as the area under the query’s stepwise precision–recall curve,

$$
\mathrm{AP}_q = \sum_k (R_{q,k} - R_{q,k-1}) P_{q,k}, \tag{S16}
$$

where targets with equal scores enter the ranking together. ROC1 measures the fraction of positives retrieved before the first false-positive hit,

$$
\mathrm{ROC1}_q = \frac{1}{|P_q|} \sum_{p \in P_q} \mathbb{I}\left\{ s(q,p) > \max_{n \in N_q} s(q,n) \right\}. \tag{S17}
$$

The reported AUROC, mAP, and ROC1 are unweighted means of the corresponding query-level values. Thus, every evaluable query contributes equally regardless of group size. Score ties are handled identically for all methods: AUROC ties receive half credit, AP groups tied targets at one threshold, and a positive tied with the highest-scoring negative does not contribute to ROC1.

**Queries without negative targets.** All 1,740 TwiFP queries contain both positive and negative targets. In SupFP, seven queries from two groups contain TT but no TF records. AUROC and ROC1 are undefined without a negative target, while assigning $AP = 1$ would add a trivial all-positive ranking. We therefore excluded these seven queries from all three metrics, giving one common evaluation set of 3,273 SupFP queries. This exclusion follows from the released metadata and was not caused by a missing structure or failed alignment.

**Sensitivity to query- and target-length normalization.** We additionally evaluated directional normalization by the query length $L_q$ or target length $L_t$ (Tables S10 and S11). For EAlign and DeepAlign, we divided the raw score by the corresponding input length; for TM-align and GTalign, we used the TM-score reported with that normalization length.

Table S10: SABmark ranking with query-length normalization. EAlign and DeepAlign scores were divided by $L_q$; TM-align and GTalign used query-normalized TM-scores. AUROC, mAP, and ROC1 are query-level means. Bold and underlined values indicate the best and second-best results within each dataset, respectively.

| Method (score) | AUROC ↑ | mAP ↑ | ROC1 ↑ |
| --- | --- | --- | --- |
| **SupFP** (3,273 queries; 60,208 pairs) | | | |
| EAlign ($E_{\text{EAlign}}/L_q$) | <u>0.9729</u> | <u>0.9761</u> | <u>0.9068</u> |
| DeepAlign (DeepScore/$L_q$) | **0.9790** | **0.9803** | **0.9099** |
| TM-align ($\text{TM-score}_{L_q}$) | 0.9564 | 0.9611 | 0.8645 |
| GTalign-CPU ($\text{TM-score}_{L_q}$) | 0.9559 | 0.9610 | 0.8643 |
| **TwiFP** (1,740 queries; 33,518 pairs) | | | |
| EAlign ($E_{\text{EAlign}}/L_q$) | <u>0.9218</u> | <u>0.9289</u> | **0.7532** |
| DeepAlign (DeepScore/$L_q$) | **0.9311** | **0.9330** | <u>0.7386</u> |
| TM-align ($\text{TM-score}_{L_q}$) | 0.8880 | 0.8963 | 0.6767 |
| GTalign-CPU ($\text{TM-score}_{L_q}$) | 0.8836 | 0.8940 | 0.6726 |

Table S11: SABmark ranking with target-length normalization. EAlign and DeepAlign scores were divided by $L_t$; TM-align and GTalign used target-normalized TM-scores. AUROC, mAP, and ROC1 are query-level means. Bold and underlined values indicate the best and second-best results within each dataset, respectively.

| Method (score) | AUROC ↑ | mAP ↑ | ROC1 ↑ |
| --- | --- | --- | --- |
| **SupFP** (3,273 queries; 60,208 pairs) | | | |
| EAlign ($E_{\text{EAlign}}/L_t$) | <u>0.9847</u> | <u>0.9856</u> | <u>0.9203</u> |
| DeepAlign (DeepScore/$L_t$) | **0.9876** | **0.9875** | **0.9229** |
| TM-align ($\text{TM-score}_{L_t}$) | 0.9802 | 0.9816 | 0.9078 |
| GTalign-CPU ($\text{TM-score}_{L_t}$) | 0.9805 | 0.9818 | 0.9089 |
| **TwiFP** (1,740 queries; 33,518 pairs) | | | |
| EAlign ($E_{\text{EAlign}}/L_t$) | **0.9675** | **0.9671** | **0.8082** |
| DeepAlign (DeepScore/$L_t$) | <u>0.9635</u> | 0.9610 | 0.7821 |
| TM-align ($\text{TM-score}_{L_t}$) | 0.9615 | <u>0.9632</u> | <u>0.8060</u> |
| GTalign-CPU ($\text{TM-score}_{L_t}$) | 0.9605 | 0.9621 | 0.8012 |

Across both datasets, $L_t$ normalization yielded higher AUROC, mAP, and ROC1 for all four methods. Under $L_q$ normalization, DeepAlign led AUROC and mAP on both datasets, while EAlign led TwiFP ROC1; under $L_t$ normalization, DeepAlign led all SupFP metrics and EAlign all TwiFP metrics. Because $L_q$ is constant within each query, it does not change the raw-score ranking for EAlign or DeepAlign, whereas $L_t$ does. We therefore retained the symmetric $L_{\min}$ normalization in the main comparison and report these directional variants as a sensitivity analysis.

**Interpretation at low false-positive rates.** Each evaluable query has at most 25 negative targets. Consequently, the first nonzero empirical false-positive rate for any query is at least $1/25 = 0.04$ and is larger for queries with fewer negatives. Smooth macro-average ROC values below 0.04 therefore depend on interpolation rather than on a directly attainable deterministic threshold. ROC1 avoids this ambiguity by reporting the directly observed recall under the strict condition of zero false-positive hits.

**Reproduction.** The same evaluation program was used for both subsets:

```
python3 experiments/03_sabmark_retrieval/evaluate_record_metrics.py supfp
python3 experiments/03_sabmark_retrieval/evaluate_record_metrics.py twifp
```

The program reconstructs the retained records directly from the JSONL source, verifies that every `record_id` has one successful result for each method, uses $(\text{group ID}, \text{query SID})$ as the query key, and applies the single-class exclusion consistently across methods and metrics. The generated tables are written to `test_results/03_sabmark_retrieval/evaluation`.
